# A designed nanopore for peptide sequencing

**DOI:** 10.64898/2026.12.28.777042

**Authors:** Zugui Peng, Ayako Ijuin, Ayaka Nakada, Rahul Deb, Nanami Takeuchi, Shoko Fujita, Kenji Usui, Izuru Kawamura, Kota Naito, Noha M. E. Elshamy, Takeshi Yokoyama, Aleksei Aksimentiev, Yoshikazu Tanaka, Ryuji Kawano

## Abstract

Nanopores are promising tools for biopolymer sequencing and molecular identification. Naturally occurring proteins have long served as primary nanopore platforms, while the bottom-up design of artificial nanopores has emerged as a challenging but attractive approach to improving sequencing capabilities. Here, we developed αHL-SVG28, a nanopore in which an α-hemolysin (αHL)-derived scaffold stabilizes the assembly of a *de novo*-designed transmembrane β-barrel and provides a platform for helicase docking. Using helicase-controlled stepwise translocation, αHL-SVG28 distinguishes peptides differing in the identity or position of a single amino acid. Experimental results and molecular dynamics simulations suggest that three consecutive amino acid residues contribute predominantly to the observed sequence-dependent current signatures. These results represent a first step toward peptide sequencing using artificially designed protein nanopores.

## Introduction

Nanopore technology has enabled advances in commercially available next-generation sequencing, allowing individual DNA molecules to be sequenced in real time.^1,2^ Beyond DNA sequencing, nanopores are now recognized as having the potential to analyze other biopolymers, including RNA, peptides, proteins, and glycans. In particular, nanopores show promise for *de novo* peptide and protein sequencing, characterization of post-translational modifications (PTMs), and analysis of heterogeneous and low-abundance peptides and proteins, complementing mass spectrometry-based methods.^3–6^ Two nanopore-based approaches have shown promise for peptide and protein sequencing. The first uses molecular motors, such as helicases, polymerases, or unfoldases, to control the translocation of peptide and protein chains.^7–10^ Motor-controlled translocation is also the gold standard in commercial nanopore DNA sequencing.^2^ The second combines protease digestion, fragment readout using nanopores functionalized with non-natural molecular probes, and sequence assembly to reconstruct the original protein sequence.^11–14^ While both approaches have demonstrated potential, direct sequencing of peptides and proteins remains a major goal in the field.

Most nanopores used for biopolymer sequencing are derived from naturally occurring pore-forming proteins. The ability of a nanopore to discriminate between different residues depends in part on the geometric and chemical properties of its sensing region. To improve sequencing capabilities, the sensing regions of various natural pore-forming proteins, including α-hemolysin (αHL), *Mycobacterium smegmatis* porin A (MspA), aerolysin (AeL) and *Escherichia coli* curli transport channel (CsgG), have been engineered.^15–23^

Advances in protein science have enabled *de novo* protein design,^24^ expanding the diversity of nanopores beyond natural pores. Over the past 5 years, strategies have been developed to construct artificial peptide and protein nanopores.^25–33^ These advances raise the possibility of applying artificial nanopores to sequencing, an area that is just beginning to be explored and is particularly attractive because of the potential to tailor the chemical and geometric properties of the sensing region at the level of the amino acid sequence. To investigate whether artificially designed nanopores could advance peptide sequencing, we adopted a chimeric strategy that combines the structural stability of a natural protein scaffold with the design flexibility of an artificial transmembrane peptide, rather than designing the entire pore structure *de novo*. ^25,26^ This strategy builds on DNA-scaffolded peptide nanopores,^34–36^ in which a DNA scaffold supports the assembly of peptides into stable and uniform pores. Here, we extended this concept by using a protein scaffold in place of a DNA scaffold. As the transmembrane peptide, we used SVG28,^29^ a *de novo*-designed β-sheet peptide previously reported by our group to form transmembrane β-barrels (Fig. 1a). SVG28 preferentially assembles into heptameric pores, although other oligomeric states are possible. To enable SVG28-based sequencing, we used the cap domain of αHL as an extramembrane scaffold to stabilize the heptameric assembly of SVG28 and provide a platform for helicase docking with the hope that the geometric and chemical properties could be preserved and be useful in peptide sequencing (Fig. 1a,b).

**Fig. 1.**
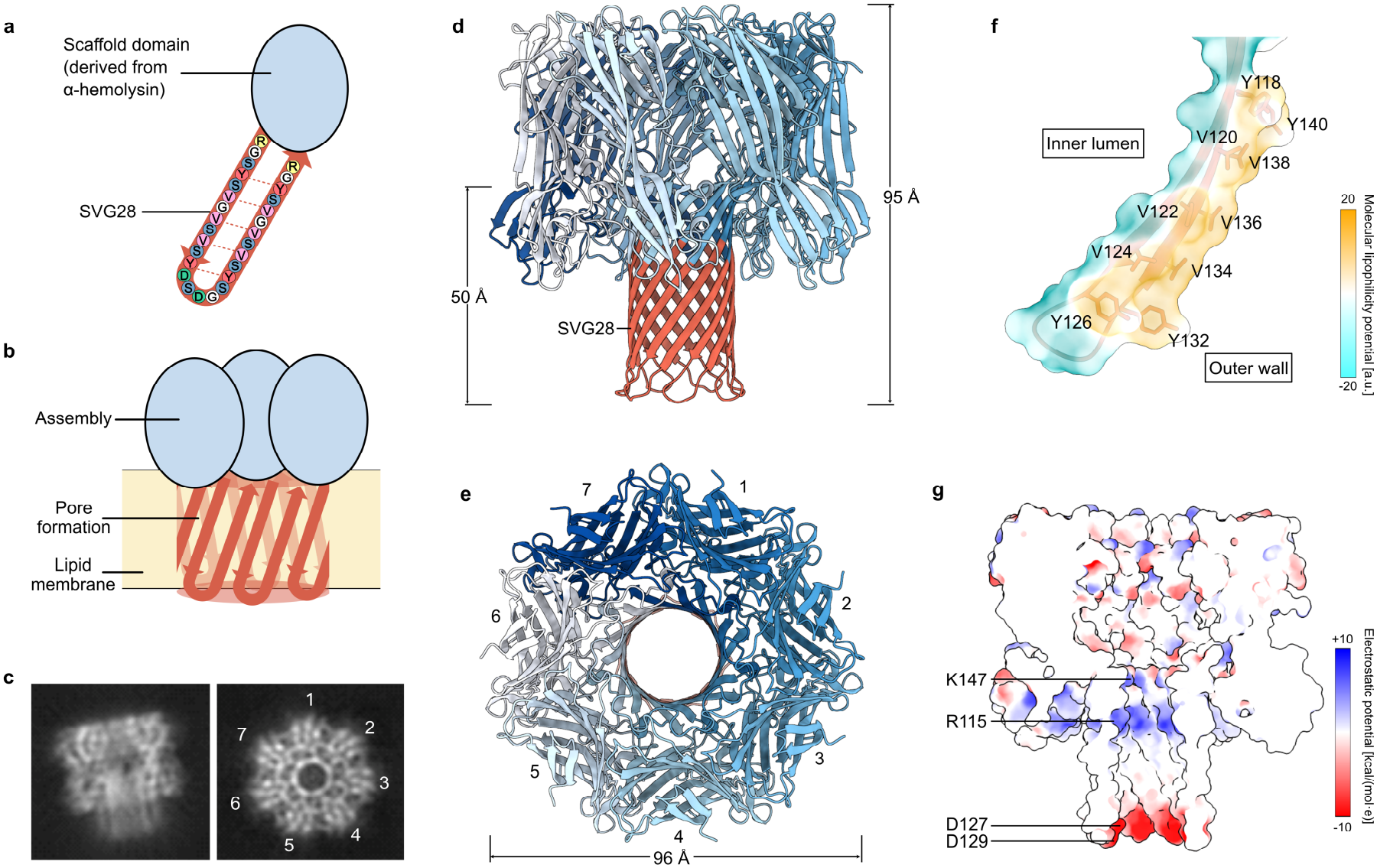
Design and cryo-EM structure of the αHL-SVG28 nanopore. **a**, Schematic of the αHL-SVG28 monomer. The SVG28 transmembrane β-sheet (orange) was fused to a scaffold domain derived from the cap domain of α-hemolysin. **b**, The scaffold domain promotes the assembly of SVG28 into nanopores. **c–g**, Cryo-EM structure of the αHL-SVG28 pore: representative 2D class averages showing side (left) and top (right) views; 3D structure of side (**d**) and top (**e**) views; close-up view of a single SVG28 β-sheet, colored by molecular lipophilicity potential according to the orange-to-blue scale (**f**); and cutaway surface representation of the pore, colored by electrostatic potential according to the blue-to-red scale (**g**).

## Results

The resulting protein, termed αHL-SVG28, was expressed in *E. coli*. Cryo-EM analysis resolved its heptameric pore structure at 1.85 Å resolution, confirming the designed β-barrel architecture (Fig. 1c-e). The pore measures 9.5 nm in height and has a maximum outer diameter of 9.6 nm. The SVG28-derived transmembrane β-barrel measures 5 nm in height and comprises 14 antiparallel β-strands. The 7 scaffold domains pack against each other in a manner similar to that in wild-type αHL, suggesting that the inter-subunit interfaces of the scaffold are largely preserved (Fig. 1d and 1e). Residues within the β-barrel were clearly resolved in the density map. The side chains of all Ser residues face the pore lumen, whereas those of hydrophobic Tyr and Val residues face outward, allowing interactions with the hydrophobic region of the lipid membrane (Fig. 1f). These orientations are consistent with the design of the SVG28 peptide pore. ^29^ In SVG28, one Arg residue (R115 in this construct) and two Asp residues (D127 and D129) are located at opposite ends of the β-barrel, creating a bipolar charge distribution along the pore axis (Fig. 1g). This distribution could contribute to ionic current rectification.^37^

Electrical conductance was characterized using the droplet contact method (Fig. 2a).^38^ αHL-SVG28 exhibited a clear and stable open state (Fig. 2b). The conductance distribution showed a single, well-defined peak at 0.6 nS (Fig. 2c), exceeding the conductance of αHL (approximately 0.4 nS) under the same conditions (0.4 M KCl). The *I*–*V* curves showed current rectification (Fig. 2e), with larger current magnitudes at positive *trans*-side potentials relative to the *cis* side than at negative potentials of the same magnitude. Molecular dynamics (MD) simulations reproduced the experimentally observed current rectification (Fig. 2d,e). The simulated distributions of electrostatic potential and ionic charge density suggest that the asymmetric charge distribution along the pore lumen may contribute to the observed current rectification (Fig. 2f,g). Specifically, the K147-R115 pair in the upper transmembrane barrel attracted anions, whereas the D127–D129 pair at its lower end attracted cations, establishing an electrostatic potential difference across the pore.

**Fig. 2.**
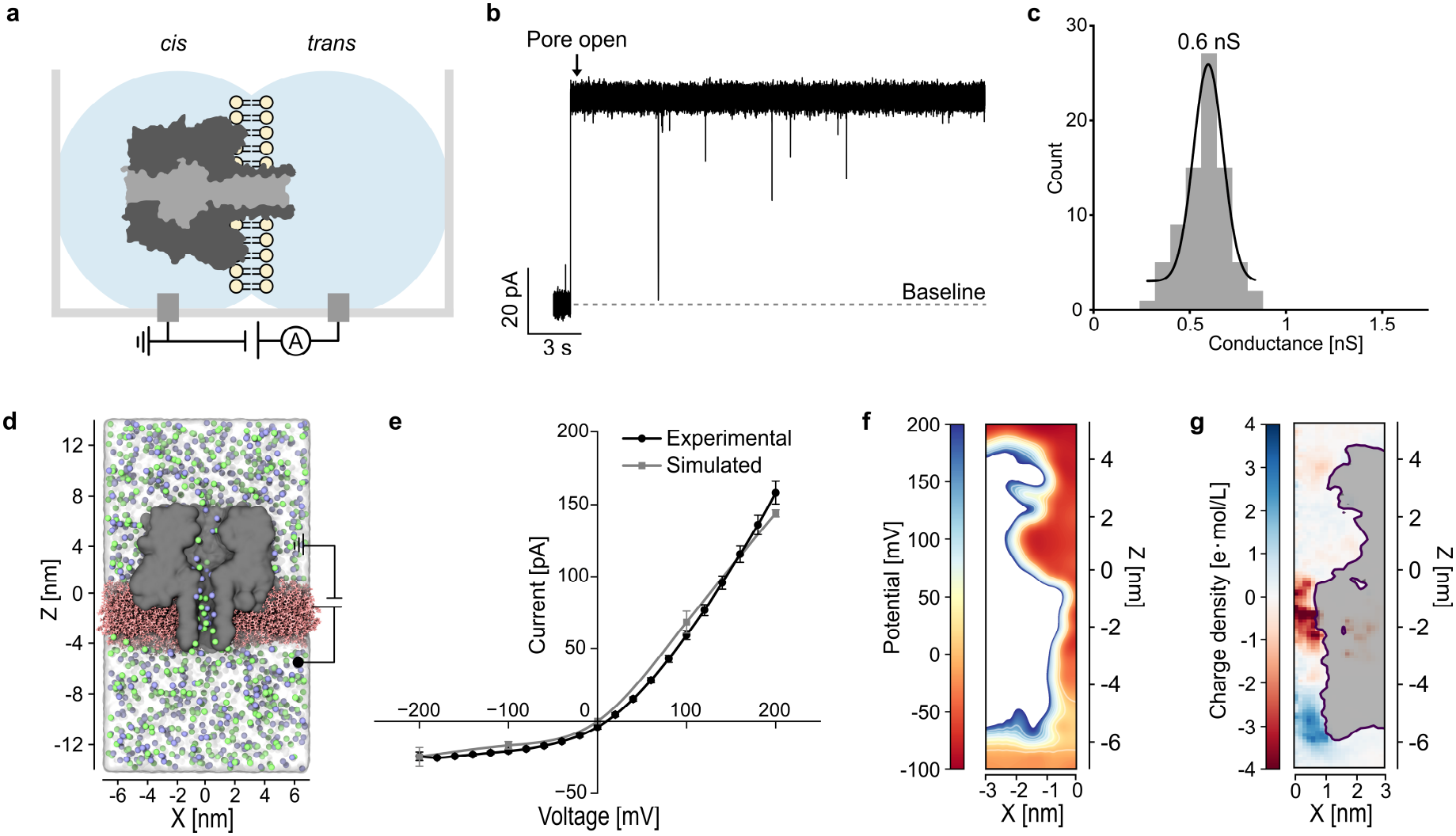
Characterization of αHL-SVG28 nanopores by single-channel recording and molecular dynamics simulations. **a,** Schematic of the single-channel recording setup for an αHL-SVG28 nanopore. An electric field was applied from the trans chamber to the cis chamber**. b,** Representative current traces of αHL-SVG28 nanopores recorded at +100 mV in 0.4 M KCl buffered with 4 mM MOPS (pH 7.0). **c,** Histogram of conductance values measured at +100 mV under the same conditions (n = 79), fitted with a Gaussian function. **d,** Molecular dynamics simulation system setup. A whole αHL-SVG28 nanopore is embedded in a PHPC lipid membrane, separating the cis and trans compartments containing water and 0.4 M KCl (semitransparent surface and spheres, respectively). **e,** Experimental and simulated current–voltage (*I–V*) curves, averaged over five individual nanopores and three simulation replicas (200 ns each), respectively. Error bars represent standard deviations. **f, g,** Electric potential (**f**) and charge density (**g**) maps at an applied voltage of 100 mV (averaged over the final 50 ns).

The sensing region of a nanopore is typically located near its constriction. We characterized the sensing region of αHL-SVG28 using a static DNA–biotin–streptavidin assay, a method previously applied to αHL,^39^ AeL^40^ and MspA^41^. Single-stranded DNA molecules bearing a 3’-terminal biotin were complexed with streptavidin before being captured and immobilized within αHL-SVG28 under an applied potential (Fig. 3a). The immobilized DNA reduced the ionic current (Fig. 3b). The residual current depended on the DNA sequence: poly(dC) yielded a higher ion current ratio (blocked-pore current/open-pore current) of 11.5 ± 1.1%, compared with 6.6 ± 0.7% for poly(dA) (Fig. 3c). To map the sensing region, we examined a series of poly(dA) strands containing a single cytosine (dC) at defined positions relative to the 3’ terminus. The largest increase in residual current was observed at position 10, with smaller increases at positions 9 and 11 (Fig. 3d). The current modulations were localized to three consecutive nucleotide positions, indicating that αHL-SVG28 has a spatially confined sensing region comparable to that of MspA.^41^

**Fig. 3.**
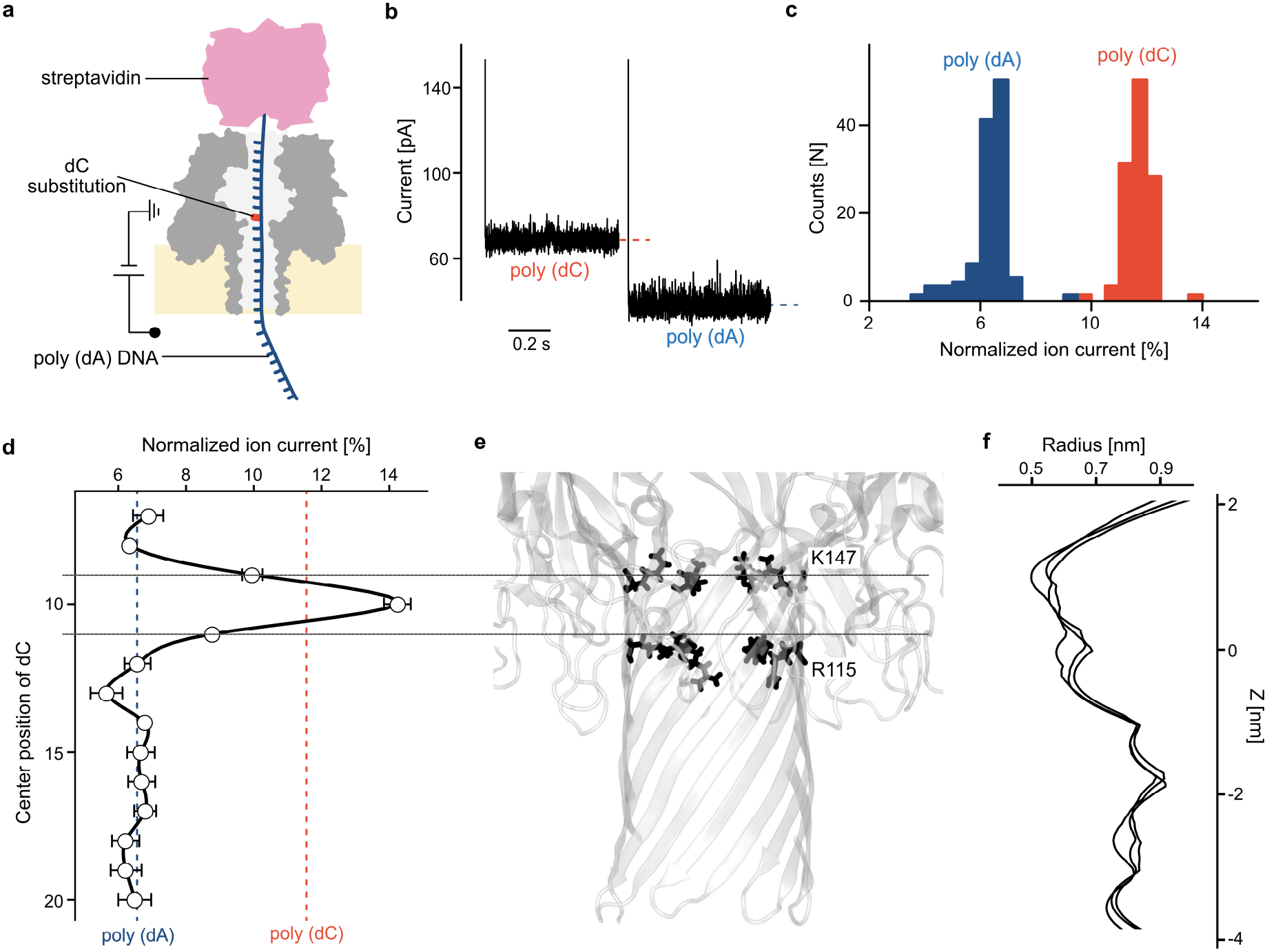
Mapping the pore constriction and sensing region using a DNA–biotin–streptavidin static strand assay. **a,** Schematic of the DNA–biotin–streptavidin static strand assay. A poly(dA) strand containing a single dC substitution is immobilized within the nanopore**. b,** Representative current traces showing pore blockade by poly(dA) or poly(dC) strands at an applied potential of +180 mV in recording buffer containing 2 M KCl, 10 mM Tris, and 1 mM EDTA (pH 8.0). **c,** Representative histograms of normalized ionic current (100 x I/I₀) during pore blockade by poly(dC) and poly(dA) oligonucleotides. **d,** Normalized ionic current (I/I₀) during blockades induced by poly(dA) strands containing a single dC substitution in αHL-SVG28 pores, plotted as a function of the position of the dC substitution. Reference lines show the normalized ionic currents for poly(dA) and poly(dC) strands. Error bars indicate standard deviation (SD). **e,** Nanopore structure after 200 ns of MD simulation, highlighting the locations of K147 and R115 (black) residues at the pore lumen. **f,** Local radius of the full-length αHL-SVG28 pore averaged over the final 100 ns of 3 independent replica simulation.

We used the results of the static-strand assay to estimate the location of the sensing region within the pore structure. Assuming an effective charge of ≈0.1e per DNA nucleotide,^42^ the total effective charge of the DNA segment spanning the 5 nm barrel is estimated to be 2.0 × 10^−19^ C. At an applied voltage of 180 mV, the spacing between adjacent nucleotides in ssDNA is estimated to be 0.4 nm.^43^ The 3’ end of the DNA was assumed to lie approximately 1 nm inside the pore from the *cis* entrance.^39^ Based on these assumptions, the sensing region was estimated to lie approximately 4.6–5.4 nm from the pore entrance. MD simulations indicate that the estimated sensing region lies between K147 and R115, where the local diameter of the pore reaches 1 nm (Fig. 3e,f).

To evaluate the potential of αHL-SVG28 for peptide sequencing, we used Hel308 helicase as a molecular motor following previously reported methods (Fig. 4a).^8–10,44^ By acting on the DNA handle in steps corresponding to approximately half a nucleotide, Hel308 can control peptide translocation through the pore,^45^ enabling sequence-dependent ionic current measurements.^8^ A 29-residue peptide consisting of a repeating Gly–Glu–Thr sequence flanked by an N-terminal Cys residue and a C-terminal azidolysine (Lys(N3)) residue, denoted as (GET)_9_, was used as the model peptide. The peptide was conjugated to a 70-nt DNA handle via its N-terminal Cys. Reproducible stepwise current patterns were observed (Fig. 4b), consistent with previous studies using Hel308 for nanopore peptide sequencing.^8,44,46^ These patterns likely reflect sequential ratcheting of the DNA, linker, and peptide through the pore. Each event was manually segmented into individual sequencing steps, defined as current plateaus bounded by signal transitions, and the mean current was calculated for each step. Given the relatively small molecular size of the linker, we tentatively assign the current peak at step 28 in Fig. 4b to the linker occupying the sensing region. Following this peak, the current gradually decreased and subsequently showed a repeating two-step pattern. The current levels varied slightly between successive cycles, suggesting that the repeating pattern may arise from the translocation of successive peptide repeats rather than repeated Hel308 backstepping. In contrast to the three-step current pattern previously observed for tandem CAT repeats in DNA sequencing with MspA using a phi29 polymerase motor,^17^ the GET repeats exhibited a two-step current pattern. This may arise from incomplete peptide extension and a mismatch between the inter-residue spacing and the helicase step size.

**Fig. 4.**
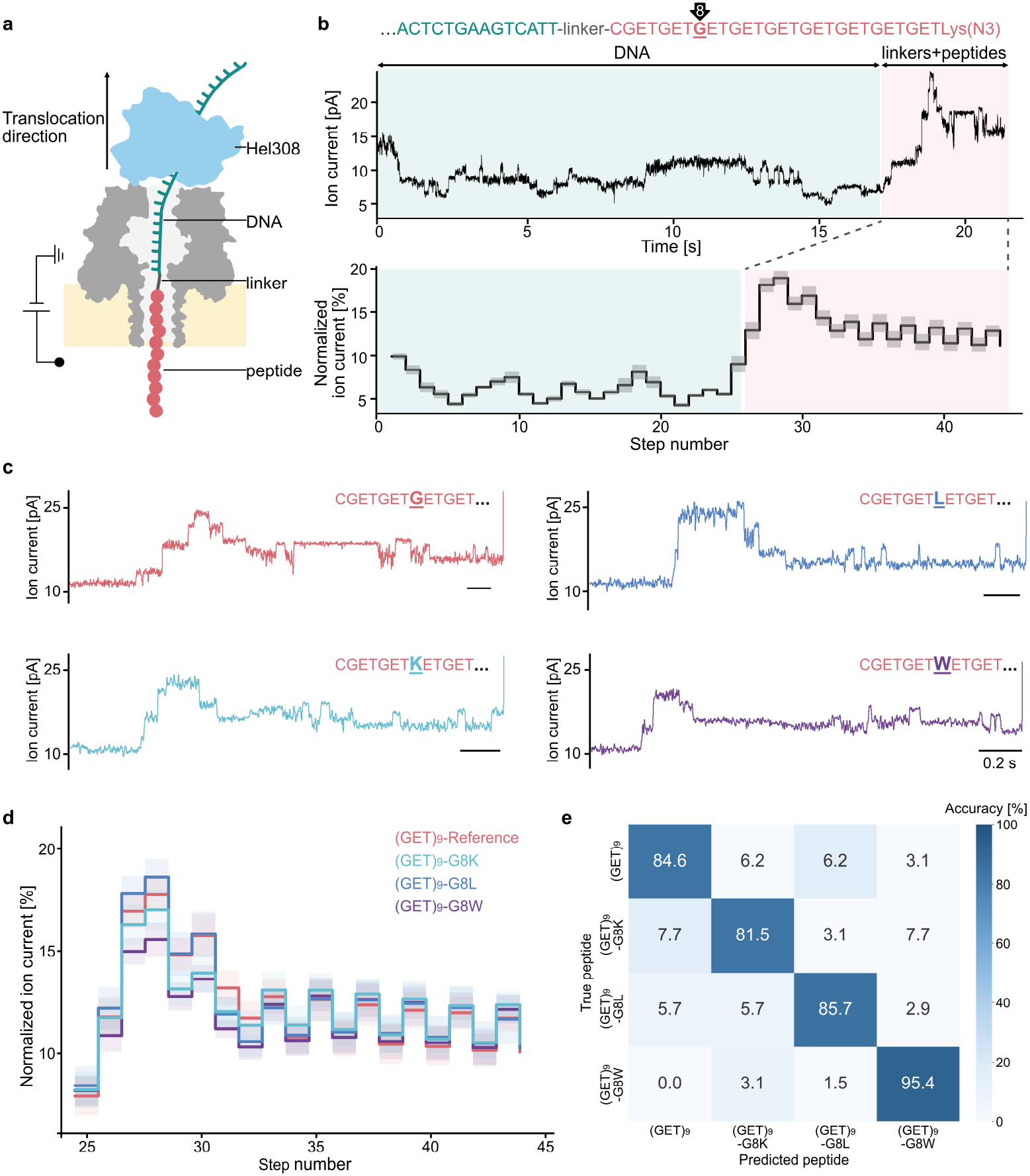
Peptide sequencing using αHL-SVG28 nanopores coupled to a Hel308 helicase molecular motor. **a,** Schematic of the peptide sequencing platform. A DNA–peptide conjugate is translocated through the nanopore by Hel308 helicase. **b,** Representative nanopore reads and consensus ionic current profiles for a DNA–peptide conjugate. Data are presented as the mean ± standard deviation of five reads for each profile. **c,** Representative nanopore reads for the (GET)_9_, (GET)_9_-G8K, (GET)_9_-G8L and (GET)_9_-G8W peptides. **d,** Consensus ionic current profiles for the four peptides, each obtained by averaging more than 50 traces per sample. Solid lines represent the mean ionic currents, and shaded regions indicate standard deviation (SD). **e,** Heatmap of test-set classification accuracies for distinguishing the four (GET)_9_ peptides by amino acid identity at position 8. More than 50 traces were used per sample. Accuracies were averaged across five runs of regularized linear discriminant analysis (RegLDA).

To examine the sequence dependence of the observed current pattern, we prepared three (GET)₉ variants in which Gly at position 8 was replaced by Leu, Lys, or Trp. We analyzed the portions of the current traces corresponding to the translocation of the linker and peptide, counting step 25 in Fig. 4b as the first step. All peptides exhibited stepwise current patterns (Fig. 4c) with distinct consensus traces (Fig. 4d). Single-residue substitutions affected the ionic current over several consecutive steps. Among the three variants, the G8W variant exhibited a lower ionic current than the parent (GET)_9_ peptide over 7 consecutive steps (steps 26-32 in Fig. 4d). The center of the affected region was located approximately 5 steps beyond the end of the DNA segment. Assuming a fully extended peptide and a displacement of approximately one amino acid residue per helicase step, this center would be expected at a position 11 steps beyond the end of the DNA segment, comprising 3 steps for the linker and 8 steps from the Cys to the substitution site. The parent (GET)_9_ peptide generally exhibited the highest current levels and the Trp variant the lowest. At step 32, the current levels followed the inverse order of the side-chain volumes of the substituted residues, although the Leu and Lys variants exhibited the highest currents at steps 28 and 33, respectively.

To quantify how reliably αHL-SVG28 nanopores can distinguish the 4 peptides differing at a single residue position, we trained machine learning models for 4-class classification of the parent (GET)_9_ peptide and its 3 single-residue variants (Fig. 4e). For each peptide, we collected more than 50 current traces from at least 6 individual nanopores. The traces were split into a training set and a held-out test set. Among the models evaluated, regularized linear discriminant analysis (RegLDA) performed best, achieving an average accuracy of 86.8% across the 4 peptide classes on the held-out test set, well above the chance level of 25% (Fig. 4e). The pairwise misclassification rates were below 8%, with the Trp variant exhibiting the highest classification accuracy (95.4%).

Two observations led us to hypothesize that the peptide was not fully extended within αHL-SVG28. First, the GET repeats produced a two-step rather than a three-step current pattern. Second, the center of the region affected by a single-residue substitution was located approximately 5 steps beyond the end of the DNA segment, rather than the 11 steps expected for a fully extended peptide. The potential drop in αHL-SVG28 (Fig. 2f) appears to be more gradual along the pore axis than that reported for MspA,^47,48^ which may affect peptide extension within the pore. We therefore hypothesized that a peptide with a higher negative charge density would experience a stronger pulling force and adopt a more extended conformation.

We next measured (EG)_13_, an alternating Glu–Gly peptide attached to DNA via an N-terminal Cys residue (Fig. 5a). Reproducible peptide-region signals exhibiting a two-step current pattern were observed (Fig. 5b). The number of current steps starting from step 25 was 23 ± 5 for (EG)_13_ and 19 ± 2 for (GET)_9_ (Fig. 5c). Peptide translocation is expected to continue until the linker reaches the helicase. The approximately 5-nm distance from the pore entrance to the sensing region corresponds to approximately 12 nucleotides, yielding an estimated upper limit of approximately 24 helicase steps. The mean step count for (EG)_13_ was close to this expected value, suggesting that (EG)_13_ was sufficiently extended to remain within the sensing region until the linker reached the helicase. This observation is consistent with our hypothesis that the higher negative charge density of (EG)_13_ promotes peptide extension. Assuming that the peptide advanced by one amino acid residue per helicase step, the two-step periodicity observed for (EG)_13_ could be attributed to the alternating Glu–Gly sequence. However, a similar two-step pattern was also observed for (GET)_9_, making it difficult to determine whether the observed periodicity reflected the underlying amino acid sequence.

**Fig. 5.**
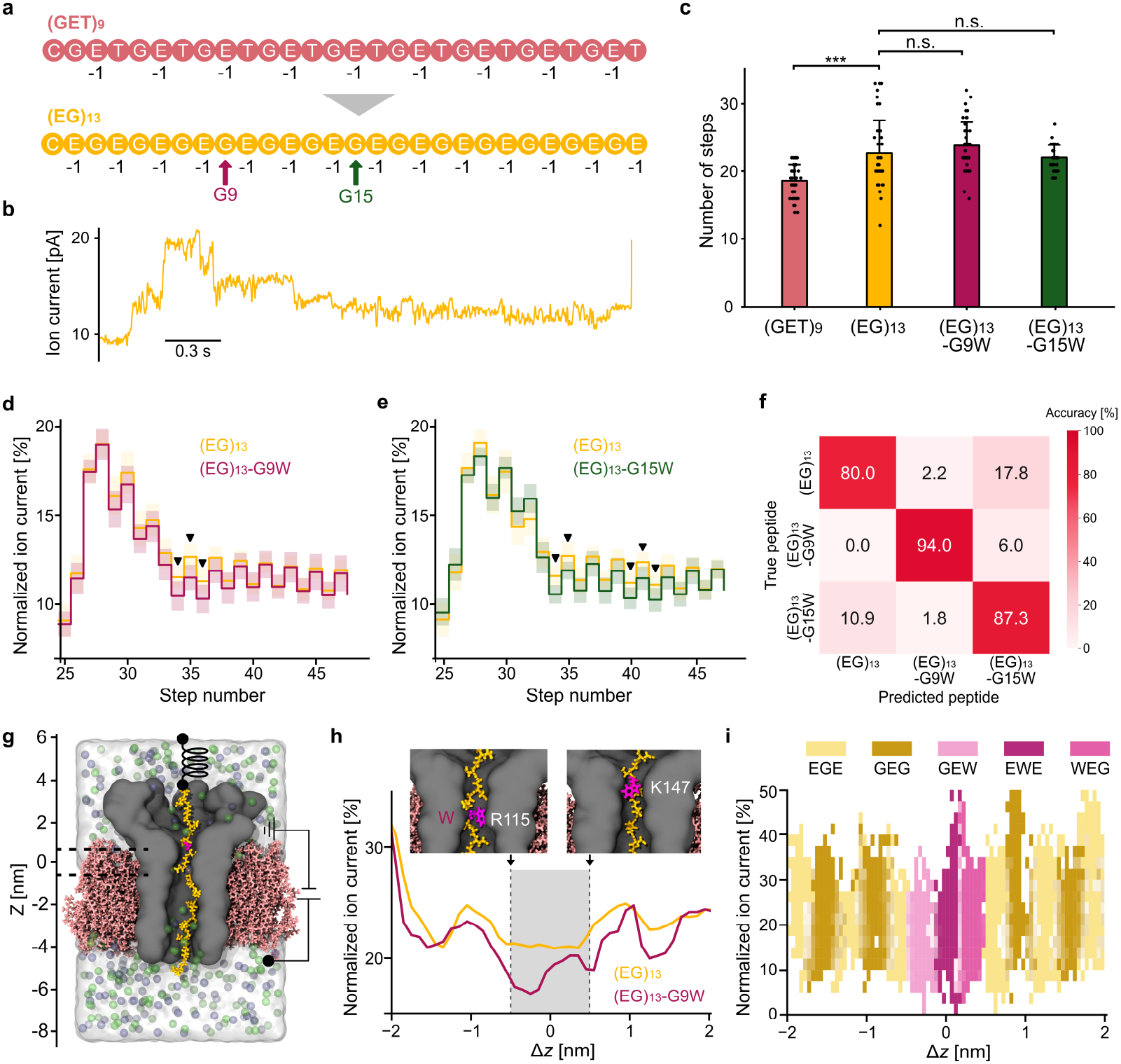
Sequencing of highly charged peptides using αHL-SVG28. **a,** Linear schematics of the (GET)_9_ and (EG)_13_ peptides. **b,** Representative nanopore reads for the (EG)_13_ peptide. **c,** Number of sequencing steps for each peptide, determined from more than 44 traces per sample. A t-test was performed (***p < 0.001). **d and e,** Consensus ionic current profiles of the (EG)_13_, (EG)_13_-G9W and (EG)_13_-G15W peptides, averaged over more than 44 traces per sample. A t-test was performed at each sequencing step. Black triangles indicate steps at which the mean ionic current of at least one variant was at least 6% lower than that of the reference peptide, (EG)_13_. **f,** Heatmap of test-set classification accuracies for distinguishing the three (EG)_13_ peptides that differ in amino acid identity at specific positions. More than 44 traces were used per sample. **g,** MD simulation of (EG)_13_ peptide (orange, residue 9 magenta) translocation through the reduced-length αHL-SVG28 nanopore (grey) embedded in a PHPC membrane (pink). A transmembrane bias of +180 mV was applied across a membrane separating the *trans* and *cis* compartments containing water and 0.4 M KCl (semitransparent surface and spheres, respectively). **h,** Relative residual current for (EG)_13_ and (EG)_13_-G9W peptides as a function of residue 9 z-displacement (Δz) relative to the nanopore constriction (R115–K147; grey slab), averaged using a 0.5 nm running window. Representative snapshots show W9 interactions with the pore surface. **i,** Heatmap showing the relative contribution of each amino acid triplet (3-mer sequence) to observations within each Δz-relative-current bin (0.05 nm × 0.025) for the (EG)_13_-G9W peptide.

Therefore, we examined whether the position of a single amino acid substitution was reflected in the ionic current profile. We prepared two (EG)_13_ variants in which Gly was replaced by Trp at position 9 or 15 (G9W and G15W, respectively). Both variants exhibited a similar number of current steps to the reference peptide (Fig. 5c). Despite their identical amino acid compositions, G9W and G15W produced distinct current profiles (Fig. 5d,e). Three-class classification of the reference peptide, G9W and G15W yielded an average classification accuracy of 87.1% across the three classes (Fig. 5f). Only 6.0% of G9W reads were misclassified as G15W, and 1.8% of G15W reads were misclassified as G9W.

We next examined whether the 6-residue difference in Trp position was reflected in the number of current steps separating the corresponding current decreases. The coefficient of variation of the current for the reference peptide averaged 5.8% across the 23 steps. We therefore focused on steps at which the mean current of either variant was at least 6% lower than that of the reference peptide. These steps formed clusters of two or three consecutive steps, with one cluster observed for G9W and two for G15W (black triangles in Fig. 5d,e). Both three-step clusters were also observed when the threshold was increased to 7%. The current decrease in G9W was centered at step 35, whereas G15W exhibited an additional current decrease centered at step 41. Notably, the 6-step separation between these clusters matched the 6-residue separation between the Trp substitution sites. This correspondence is consistent with the passage of approximately one amino acid residue through the sensing region per helicase step. Assuming this correspondence, the three-step span of both clusters suggests that three consecutive amino acid residues may make a major contribution to the ionic current at each step. However, smaller current changes outside these clusters and the additional current decrease observed for G15W suggest that residues outside this region may also contribute to the ionic current.

To investigate how the position of Trp within the nanopore affects the ionic current, we performed MD simulations of (EG)_13_ and G9W placed at several positions along the pore axis (Fig. 5g). G9W generally exhibited a lower relative residual current than the reference (Fig. 5h), consistent with experimental results. The difference in current between the two peptides was most pronounced when W9 was near R115 and decreased as W9 approached K147. This result is consistent with the experimentally observed current decrease for G9W at steps 34–36 (Fig. 5d). The simulations yielded higher relative residual currents than those measured experimentally. This discrepancy may be due in part to the use of a truncated nanopore and the omission of the DNA handle, linker, and helicase from the simulations. The simulations also showed that the constriction between R115 and K147 accommodated three to four amino acid residues of the extended peptide. As W9 passed through the constriction, the amino acid triplet closest to the center of the constriction changed from GEW to EWE to WEG (Fig. 5i). Assuming that the peptide advanced by approximately one residue per helicase step, the estimated occupancy of three to four residues is broadly consistent with the experimental observation that the current decrease for G9W spanned three consecutive steps. However, residues outside the constriction may also have contributed to the decrease in current.

## Discussion

In this study, we developed a nanopore for peptide sequencing using a chimeric strategy that combines a *de novo*-designed transmembrane peptide with a natural protein scaffold. The cryo-EM structure determined at 1.85 Å resolution confirmed that SVG28 assembled into a heptameric β-barrel with the intended arrangement of amino acid side chains. This result demonstrates that a natural protein scaffold can support the assembly of a designed transmembrane peptide into a structurally well-defined nanopore. Using Hel308 helicase to control peptide translocation, we distinguished four peptides differing by a single amino acid with an average classification accuracy of 86.8%. Furthermore, when the position of Trp in the (EG)_13_ peptide was shifted by 6 residues, an additional current decrease was observed 6 steps later, consistent with the difference in Trp position. These results demonstrate that αHL-SVG28 can distinguish amino acid substitutions based on both their identity and position within peptide chains. The current decrease associated with the Trp substitution was most pronounced over three consecutive helicase steps. Consistent with this observation, MD simulations suggest that three consecutive amino acid residues make a major contribution to the ionic current. Further investigation is needed to elucidate how neighboring residues and peptide conformation influence the current response. One advantage of our chimeric strategy is that the amino acid sequence of the transmembrane region can be designed independently of the protein scaffold. This design flexibility may allow us to tailor the structural and chemical properties of the sensing region for peptide recognition. Our results represent a step toward *de novo* peptide sequencing using artificially designed nanopores.

## Methods

### Expression and purification of αHL-SVG28

Recombinant pET-28a(+) expression vectors encoding the αHL-SVG28 variant protein pore with a C-terminal His_6_ tag and carrying a kanamycin resistance gene were transformed into *Escherichia coli* BL21(DE3) competent cells. The transformed cells were plated on LB agar containing kanamycin and incubated overnight at 37 °C. A single colony was picked and grown overnight at 37 °C with shaking. The overnight culture was then used to inoculate a larger-volume culture, which was grown until the optical density at 600 nm (OD_600_) reached 0.6–0.8. Protein expression was induced with 0.2 mM of IPTG, and the cells were cultured overnight at 25 °C with shaking.

The cells were harvested by centrifugation and resuspended in wash buffer (200 mM NaCl, 10 mM imidazole, and 20 mM Tris–HCl, pH 8.0). The cells were lysed by sonication on ice for 20 min. The lysate was clarified by centrifugation, and the supernatant was collected and passed through a 0.45 μm syringe filter. The filtered supernatant was then loaded onto an open column packed with Ni Sepharose™ 6 Fast Flow resin (Cytiva). The column was washed with wash buffer, and bound proteins were eluted stepwise using wash buffers containing 31, 62, 125, 250, and 500 mM imidazole. Protein expression and oligomerization were assessed by SDS–PAGE. The pores were further purified by size-exclusion chromatography using Superdex 200 pg (Cytiva), and fractions containing oligomeric protein pores were identified by SDS–PAGE and collected.

### Structural analysis of nanopores using cryo-EM

A 3-µL aliquot of purified αHL-SVG28 was applied onto freshly glow-discharged (10 mA for 10 s; Auto Fine Coater, JEOL) custom carbon-coated Quantifoil R1.2/1.3 Cu 200-mesh grids (Quantifoil Micro Tools GmbH). The grids were plunge-frozen into liquid ethane using a Vitrobot Mark IV (Thermo Fisher Scientific) at 4 °C and 100% humidity. Cryo-EM data were collected on a CRYO ARM 300 II (JEOL) operated at an accelerating voltage of 300 kV. Movie stacks were acquired using a K3 direct electron detector (Gatan) controlled by SerialEM at a nominal magnification of 60000×, corresponding to a calibrated pixel size of 0.788 Å/pixel. A total of 6450 movies were recorded with an accumulated dose of 40 electrons/Å².

All image-processing steps were performed in CryoSPARC. Patch motion correction and patch CTF estimation were applied to the raw movie stacks, after which poor-quality micrographs were discarded through Manually Curate Exposure based on CTF fit resolution and visual inspection. Initial particles were picked using a blob picker, extracted with a box size of 384 × 384 pixels, and subjected to iterative rounds of 2D classification. Selected particles were used for ab initio reconstruction followed by homogeneous refinement. 2D projections generated from this initial 3D map were subsequently employed as templates for template-based auto-picking. Following multiple rounds of 2D classification, ab initio reconstruction, and heterogeneous and homogeneous refinements, the particle set was further refined using non-uniform refinement and homogeneous refinement with global CTF refinement and C7 symmetry imposed. The top-view 2D class averages revealed a heptameric assembly of αHL-SVG28 (Fig. 1c). The final reconstruction reached an overall resolution of 1.85 Å, determined by the gold-standard Fourier shell correlation (FSC) criterion at 0.143.

For model building, an initial model of αHL-SVG28 was generated by rigid-body fitting the crystal structure of wild-type αHL (PDB ID: 3ANZ) into the cryo-EM density map using UCSF ChimeraX. The β-barrel region, corresponding to the sequence derived from SVG28, was manually built using Coot. The model was then refined through iterative cycles of manual adjustment in Coot and real-space refinement in Phenix. All structural figures were prepared using UCSF ChimeraX.

### Electrophysiological characterization of nanopores

Bilayer lipid membranes (BLMs) were formed in microdevices using the droplet contact method at room temperature.^49^ An aperture (∼100 µm in diameter) separating the *cis* and *trans* compartments was first treated with 0.2 µL of DPhPC solution (20 mg/mL in decane). The *trans* compartment was then filled with 5 µL of buffer (0.4 M KCl and 4 mM MOPS, pH 7.0), while the cis compartment was filled with 4.8 µL of the same buffer, followed by the addition of 0.2 µL of nanopore solution to achieve a final nanopore concentration of 10–100 nM. Channel currents were amplified using a Pico patch-clamp amplifier (Tecella, USA), low-pass filtered at 8 kHz, and sampled at 40 kHz. To obtain the current-voltage (*I-V*) curves of nanopores, different electric potentials from -200 mV to 200 mV were applied, where the potential was increased by 25 mV. Data were averaged over 5 individual nanopores. The mean open-pore current was calculated for each potential. The single-channel conductance distribution was obtained from 79 independent pore formation events and fitted with a Gaussian function.

### Mapping the sensing region using a static DNA strand assay

Poly(dA) DNA strands containing a single dC substitution and a 3’-terminal biotin modification were purchased from Integrated DNA Technologies. The DNA strands used in this assay included poly(dA), poly(dC), and poly(dA) strands containing a single dC substitution at different positions. All strands were modified with biotin at the 3’-terminus. Each strand was incubated with monovalent streptavidin at a DNA-to-streptavidin molar ratio of 5:3 (final concentration, 33 μM) for 20 min at room temperature to form DNA–biotin–streptavidin complexes. The resulting complexes were diluted to 1 μM in recording buffer containing 2 M KCl, 10 mM Tris, and 1 mM EDTA (pH 8.0). A potential of +180 mV was initially applied to the trans side to drive the DNA into a single open pore. Capture of an ssDNA strand produced a stepwise decrease from the open-pore current to a lower, stable blockade current. The potential was then switched to −180 mV to eject the immobilized DNA before being returned to +180 mV. This cycle was repeated more than 100 times for each ssDNA species. The mean current during each blockade (*I*) was expressed as a percentage of the open-pore current (*I*_0_).

### Peptide sequencing with nanopores

For peptide sequencing, HPLC-purified DNA oligonucleotides bearing a 5’-Amino Modifier C3 modification were purchased from Eurofins. An iodoacetyl group was introduced at the 5’-terminus by reaction with N-succinimidyl iodoacetate, following a previously reported protocol.^50^ The modified oligonucleotides were recovered by ethanol precipitation and subsequently reacted with cysteine residues in the peptides. The resulting DNA–peptide conjugates were purified by 20% PAGE and washed with Milli-Q water using Amicon centrifugal filters. The purified conjugates were quantified by measuring their absorbance at 260 nm and then mixed with a cholesterol-tagged complementary strand at a target-to-complementary strand molar ratio of 1:2. The strands were annealed by incubation at 95 °C for 5 min, followed by immediate cooling to 65 °C and gradual cooling to 25 °C over 200 min. The gene encoding Hel308 helicase from Thermococcus gammatolerans (accession number WP_015858487.1) was cloned into the pET-28b(+) vector, and the protein was expressed in-house. BLMs were formed using the same droplet contact method. To improve bilayer stability, DPhPC was dissolved in a mixture of silicone oil AR20 and decane (2:3, v/v) instead of decane alone. Both the *trans* and *cis* chambers were filled with sequencing buffer containing 400 mM KCl, 10 mM MgCl_2_, and 10 mM HEPES (pH 8.0). Nanopores, DNA–peptide conjugates, Hel308, ATP, and DTT were added to the cis compartment at final concentrations of 100 nM, 30 nM, 175 nM, 1 mM, and 1 mM, respectively. All experiments were performed at room temperature under an applied potential of +180 mV. Channel currents were amplified using a Pico patch-clamp amplifier, low-pass filtered at 8 kHz, and sampled at 40 kHz.

Nanopore sequencing events were identified in raw electrophysiological traces based on characteristic signal transition patterns and extracted for analysis. The events were then low-pass filtered at 100 Hz using Clampfit 11.0.3 (Molecular Devices). Each event was manually segmented into individual sequencing steps, defined as current plateaus bounded by signal transitions. We aligned events by assigning the peak of each event to step 28 . We then counted step 25 (relative step −3), three steps before the peak, as the first step of each aligned event. We calculated the normalized ion current by dividing the ion current at each step by the open-level current. The mean current of each step was calculated for subsequent analysis. Samples containing at least one data point with an absolute modified Z-score greater than 3.5, calculated using the median absolute deviation (MAD), were excluded; all remaining samples were included in the statistical analysis.

### Machine learning-based classification of peptide variants

Machine learning-based classification was performed in Python 3 using scikit-learn. Normalized mean currents from steps shared across all peptides were used as input features. We assigned individual events to the training and test sets without grouping them by nanopore. The dataset was split into a training set (75%) and a held-out test set (25%). Five classifiers were compared: linear discriminant analysis (LDA), regularized linear discriminant analysis (RegLDA), a support vector machine (SVM) with a linear kernel, an SVM with a radial basis function kernel, and a random forest. The classifiers were evaluated on the training set using stratified fivefold cross-validation with three random repeats. RegLDA achieved the highest mean cross-validation accuracy across the three repeats and was selected for further analysis.

To assess how sensitive RegLDA accuracy was to the train–test split, we repartitioned the same datasets used for model selection into training (75%) and test (25%) sets at the event level using 5 different random seeds. Events in these test sets could therefore have contributed to model selection. For each split, hyperparameters were tuned by cross-validation on the training set using GridSearchCV. The hyperparameter combination that yielded the highest mean cross-validation accuracy was selected, and the model was refitted on the full training set and evaluated on the corresponding test set. Test accuracy was recorded for each split, and the five test-set confusion matrices were averaged element-wise.

### Molecular Dynamics Simulations

All-atom molecular dynamics (MD) simulations were performed using GROMACS (v2026.0)^51^ based on the cryo-EM structure of the protein nanopore. Whole and reduced-length (residues 101-160; preserving the sensing region) nanopore structures were separately simulated in PHPC membranes comprising 500 and 200 lipids (250 and 100 lipids per leaflet, respectively), constructed using CHARMM-GUI Membrane Builder.^52^ A ∼6 nm cylindrical pore was generated at the bilayer centre using an inverted flat-bottom potential, into which the nanopore was inserted. The systems were solvated with approximately 148,700 and 27,600 water molecules and 1,350 and 300 K⁺ and Cl⁻ ions, respectively, to achieve a target KCl concentration of 0.4 M; additional counterions were added for charge neutralization. Initial system dimensions were approximately 14 × 14 × 28 and 9 × 9 × 14 nm³, respectively. The CHARMM36^53^ force field was used for the protein and lipids, together with the TIP3P water model and CUFIX ion corrections.^54^

The systems were energy-minimized using steepest descent, followed by 6 ns of restrained NVT equilibration (time step increased from 0.5 to 1 fs) with positional restraints on nanopore backbone and side-chain atoms. This was followed by 45 ns of restrained NPT equilibration (time step increased from 1 to 2 fs), with restraints gradually reduced. Pressure was maintained at 1 bar using the Parrinello–Rahman barostat with semi-isotropic coupling (τ = 5 ps; compressibility = 4.5 × 10⁻⁵ bar⁻¹). A further 50 ns of restrained NPT equilibration was performed with protein Cα positional restraints of 400 kJ mol⁻¹ nm⁻² and a 2 fs time step, giving a total equilibration period of 101 ns. Triplicate 200 ns NVT production simulations were then performed with a 2 fs time step and constant transmembrane bias voltages applied along the z-axis (electric-field MD), using average box dimensions from the final 5 ns of the NPT trajectory. Protein Cα atoms remained harmonically restrained with a force constant of 400 kJ mol⁻¹ nm⁻² throughout production.

For peptide-sequencing simulations, the equilibrated 200 ns reduced-length nanopore production system was used. The extended peptide was positioned along the nanopore z-axis, with its N- and C-termini facing the cis (αHL scaffold) and trans sides, respectively. Positional restraints were applied during equilibration, following the nanopore protocol. Subsequently, 200 ns of electric-field NVT simulations were performed with harmonic restraints (4,000 kJ mol⁻¹ nm⁻²) between terminal Cα atoms to maintain peptide length and on the N-terminal Cα atom to prevent axial displacement. The peptide was then translated along the z-axis by constant-velocity umbrella pulling (0.1 Å ns⁻¹) over 500 ns, using a moving harmonic restraint (4,000 kJ mol⁻¹ nm⁻²) between the N-terminal Cα atom and the COM of the constriction region (R115 and K147 across all seven protomers), while maintaining peptide length. Subsequently, 52 independent 200 ns electric-field NVT simulations were performed at z-positions spaced ∼1 Å apart, with harmonic restraints maintaining the N-terminal position and peptide length. The tryptophan-substituted peptide was simulated identically (52 independent simulations of 200 ns each), replacing glycine at position 9 with tryptophan while retaining the initial backbone structure.

The leap-frog integrator and Verlet cutoff scheme (1.2 nm cutoff; neighbor-list updates every 20 steps) were used. Electrostatic interactions were calculated using particle-mesh Ewald (PME) with a 1.2 nm real-space cutoff, while van der Waals interactions employed a force-switch function between 1.0 and 1.2 nm. Temperature was maintained at 295 K using the velocity-rescaling (V-rescale) thermostat (τ = 1 ps), and hydrogen-involving bonds were constrained using LINCS. Periodic boundary conditions were applied in all three dimensions.

Trajectories were visualized and analyzed, and snapshots generated, using Visual Molecular Dynamics (VMD).^55^ Ion-density maps were calculated with the VMD VolMap plug-in, and pore radii were analyzed using HOLE.^56^ Open-pore currents were calculated by the ion-displacement method, as described previously,^8^ using a 20 Å-thick z-slab and a 20 Å radial cutoff in the xy-plane, both centered on the nanopore constriction to reduce thermal noise. Peptide-induced blockade currents were calculated using the Steric Exclusion Model (SEM)^57^ at 1-ns intervals during the final 100 ns of each simulation and normalized to the average open-pore SEM current, yielding 5,200 instantaneous relative residual-current measurements (52 independent simulations of 200 ns each) per peptide sequence. For each frame, the 3- and 4-amino-acid sequence motifs closest to the sensing region were selected, provided all residues lay within the ∼1 nm constriction, and assigned the corresponding SEM relative current for heatmap generation.

## AUTHOR INFORMATION

### Funding Sources

This work is supported by JSPS (25K24709, 26H01457, and 26K17875), JST-CREST (JPMJCR21B2), and JST ASPIRE (JPMJAP2505).

## ACKNOWLEDGMENTS

We thank Yumi Umehara and Mizue Nagao at Tokyo University of Agriculture and Technology for their technical assistance with the experiments. We also thank Takashi Osanai for setting up the computational environment for cryo-EM data analysis, and Dr. Keisuke Motone at Osaka University for helpful discussions on ionic current data analysis. Part of this study was carried out using the TSUBAME4.0 supercomputer at Institute of Science Tokyo.

## Notes

### Competing Interest Statement

The authors have declared no competing interest.

